# Methodological considerations for heartbeat-evoked potential analysis in mice

**DOI:** 10.64898/2026.12.22.776048

**Authors:** Martin Drevet, Maxence Constant, Frédéric Chauveau, Charles Verdonk

## Abstract

Heartbeat-evoked potentials (HEPs) are increasingly recognized as an electrophysiological marker of the cortical processing of cardiac signals and have become an important measure for characterizing interoception in humans. Although rodent models offer unique opportunities to investigate the neural mechanisms underlying HEPs, methodological guidance for their extraction and analysis remains scarce. To date, only a handful of studies have reported HEPs in rodents, and no detailed processing pipeline has been described. Here, we present a practical processing pipeline for the extraction of HEPs from electroencephalographic (EEG) and electrocardiographic (ECG) recordings in freely behaving mice. We describe and justify each processing step, including filtering, automated rejection of movement artifacts, adaptation of the Pan-Tompkins algorithm to murine ECGs, selection of an appropriate analysis window, correction of the cardiac field artifact, and baseline correction. Methodological choices are discussed in light of current recommendations for human HEP research and the physiological characteristics specific to mice. The proposed framework was developed and evaluated using continuous 24-hour EEG-ECG recordings acquired in freely behaving mice across multiple vigilance states. The pipeline enabled the extraction of identifiable heartbeat-locked EEG waveforms while addressing methodological challenges associated with murine electrophysiology. By describing the methodological adaptations required for murine HEP analysis, this work provides a practical framework that may facilitate the standardization, reproducibility, and wider adoption of HEP research in rodent models, thereby strengthening translational investigations of brain–heart interactions.

## INTRODUCTION

Interoception, the sensing and processing of internal bodily signals, plays a fundamental role in brain–body interactions. Among the neural measures used to investigate cardiac interoception, heartbeat-evoked potentials (HEPs) are electrophysiological responses time-locked to individual heartbeats, thought to reflect cortical processing of cardiac signals (Park & Blanke, 2019). In humans, HEPs have been associated with cognitive and affective processes, including heartbeat perception, emotional processing, and conscious awareness (Park & Blanke, 2019). Their relevance to cardiac interoception is further supported by associations with behavioral measures of interoceptive accuracy and functional connectivity within brain networks involved in interoceptive processing (Fittipaldi et al., 2020). Accordingly, HEPs have attracted increasing interest as a potential tool for investigating interoceptive processing in both healthy individuals and clinical populations (Coll et al., 2021; Wang et al., 2026).

Despite substantial advances in human research, the neural mechanisms underlying HEPs remain incompletely understood. Animal models offer opportunities to investigate the cellular and circuit-level mechanisms of interoceptive processing through invasive electrophysiological recordings and targeted experimental manipulations, enabling causal investigations that complement human studies (Avidan et al., 2026; Verdonk et al., 2025). However, investigations of heartbeat-related cortical activity in rodents remain extremely scarce, with only a few studies examining corticocardiac interactions (Li et al., 2015) or reporting putative HEPs (Shiramatsu et al., 2024). Although these studies provide preliminary evidence of brain–heart interactions in rodents, the correspondence between rodent heartbeat-related cortical responses and human HEPs remains to be established.

Despite the increasing use of HEPs in human research, methodological approaches remain highly heterogeneous. Two recent reviews have highlighted substantial variability in signal preprocessing, heartbeat-locked epoch selection, baseline correction, and cardiac field artifact (CFA) removal, together with inconsistencies in the reporting of critical processing parameters (Steinfath et al., 2026; Virjee et al., 2026). These methodological challenges are particularly relevant to rodent studies, where substantially higher cardiac and respiratory frequencies, shorter cardiac cycles, and constraints associated with limited EEG electrode coverage may require specific adaptations of human-derived processing approaches. However, unlike human HEP research, for which methodological recommendations are now emerging, no standardized analytical framework has yet been established for HEP extraction in mice.

The present study aimed to develop and describe a practical analytical pipeline for extracting HEPs from simultaneous EEG and ECG recordings in freely behaving mice. Using an exploratory dataset, we detail the adaptations required to address the physiological and technical challenges specific to murine electrophysiology, including signal preprocessing, heartbeat detection, epoch selection, CFA correction, and baseline correction. By providing a transparent methodological framework, this work seeks to facilitate reproducible HEP investigations in rodent models.

## METHODS

### 1. Animals and electrophysiological recordings

The present study was conducted as an exploratory secondary analysis of electrophysiological recordings originally acquired for a separate experimental investigation. The dataset comprised three recordings from two male Swiss mice (10–12 weeks old), including two recordings from the same animal. Animal housing conditions, surgical procedures, and electrode implantation protocols have been described previously (Lardant et al., 2026).

Electroencephalographic (EEG) and electrocardiographic (ECG) signals were simultaneously recorded in freely behaving mice over continuous 24-hour sessions. EEG activity was recorded from electrodes implanted over the right frontal (AP +2, ML +1.5 mm) and left parietal (AP −2, ML −1.5 mm) cortical regions, with a cerebellar reference electrode (AP −6, ML +2 mm). ECG activity was recorded using two electrodes positioned at the thoracic and suprascapular muscle levels. Recordings were performed in individual recording boxes, with animals connected to the acquisition system through a head-mounted connector. EEG and ECG signals were acquired synchronously using a sampling frequency of 1024 Hz. Raw recordings were subsequently downsampled to 256 Hz for further processing.

Vigilance states (wakefulness, non-rapid eye movement (NREM) sleep, and rapid eye movement (REM) sleep) were automatically classified in 5-s epochs using a MATLAB-based algorithm with automated classifications subsequently verified by visual inspection (Lardant et al., 2026). HEP analyses were performed separately for each vigilance state.

### 2. Overview of the HEP analysis pipeline

EEG and ECG data were processed using custom scripts developed in Matlab (version R2026a; MathWorks®), including functions extracted from the toolbox EEGLAB (version 2026.1.0; (Delorme & Makeig, 2004)).

#### 2.1. EEG and ECG filtering

EEG and ECG signals were band-pass filtered between 0.5 and 40 Hz. The 40-Hz low-pass cutoff was selected to attenuate high-frequency noise, including muscle artifacts and power-line interference. Given the higher cardiac (∼7 Hz) and respiratory (∼3 Hz) frequencies in mice compared with humans, three high-pass cutoff frequencies were initially evaluated: 5 Hz, to attenuate respiratory-related artifacts while preserving activity potentially associated with the cardiac rhythm; 3 Hz, to attenuate respiratory-related low-frequency activity while limiting the removal of potentially relevant neural signals; and 0.5 Hz, consistent with commonly used human HEP methodologies (Steinfath et al., 2026). As no noticeable differences in signal quality were observed across these settings, the lowest cutoff (0.5 Hz) was retained to maximize preservation of potentially relevant neural activity (de Cheveigné & Nelken, 2019). Filtering was performed using MATLAB’s *filtfilt* function, which applies forward-backward zero-phase filtering to avoid phase shifts. Preserving temporal alignment between EEG signals and ECG-derived R-peaks is essential for accurate heartbeat-locked epoching and HEP computation (Steinfath et al., 2026).

#### 2.2. Motion artifact rejection

Continuous EEG and ECG recordings in freely behaving mice are particularly susceptible to movement-related artifacts. Although independent component analysis (ICA) is widely used for artifact removal in human HEP research (Steinfath et al., 2026), its application to our recordings is limited by the spatial information available from only two EEG channels and may increase computational demands when processing continuous 24-hour recordings. We therefore adopted a kurtosis-based, threshold-driven approach to automatically identify and reject contaminated segments based exclusively on the ECG signal. Kurtosis, a fourth-order statistical measure, is sensitive to atypical amplitude distributions associated with transient artifacts, including those induced by movement (Delorme et al., 2007).

The ECG signal was divided into consecutive, non-overlapping 1.25-s windows, with any remaining samples at the end of each recording discarded. Windows were retained only when ECG kurtosis exceeded 5, the maximum ECG amplitude remained below a predefined upper threshold, and the minimum ECG amplitude remained above a predefined lower threshold. Amplitude thresholds were determined through visual inspection and adjusted according to the recording and vigilance state, with lower and upper limits of −1 and +2 mV, respectively, or −2 and +3 mV during wakefulness in the two recordings from the second mouse. Rejected windows were subsequently removed from the ECG and both EEG channels simultaneously.

#### 2.3. R-peak detection

Cardiac R-peaks were automatically detected in the ECG using a modified Matlab implementation of the Pan–Tompkins algorithm (written by Sedghamiz, 2014 and available on Mathworks website; (Pan & Tompkins, 1985)). Originally developed for human ECG recordings, the algorithm was adapted to accommodate the higher heart rate (approximately 400–700 beats/min) and resulting shorter cardiac intervals in mice. Specifically, the minimum R–R interval was reduced from 200 to 50 ms to account for the higher murine heart rate, while the moving-average window (150 to 50 ms) and T-wave discrimination interval (360 to 75 ms) were adjusted empirically based on visual inspection of the ECG traces. R-peak detection was subsequently verified by visual inspection.

#### 2.4. HEP extraction

EEG signals were segmented into heartbeat-locked epochs extending from 50 ms before to 100 ms after each detected ECG R-peak. In contrast to the longer epochs commonly used in human HEP research (typically −200 to +600 ms relative to the R-peak) (Steinfath et al., 2026), this shorter window was selected based on visual inspection of the ECG traces to accommodate the substantially shorter cardiac cycles in mice while minimizing overlap with adjacent heartbeats.

#### 2.5. Cardiac field artifact correction

The cardiac field artifact (CFA), arising from the propagation of cardiac electrical activity to EEG electrodes, represents a major confound in HEP analysis because it is time-locked to the heartbeat and therefore persists after epoch averaging (Dirlich et al., 1997). In human HEP research, ICA is commonly used to identify and remove CFA-related components from multichannel EEG recordings (Steinfath et al., 2026). However, its application to our recordings is constrained by the limited spatial information provided by only two EEG channels (frontal and parietal). To address this limitation, we included the ECG signal as a third input channel in the ICA decomposition, which was performed using the *runica()* function implemented in EEGLAB (version 2026.1.0; (Delorme & Makeig, 2004)). This approach was intended to provide an additional cardiac reference signal to facilitate the identification of the CFA-related component in the EEG signals.

Importantly, cardiac electrical activity is recorded at different body locations by ECG and EEG electrodes, resulting in a temporal offset between the ECG R-peak and the corresponding CFA deflection in the EEG signals. Because ICA operates on temporally corresponding samples across input channels, this offset motivated an additional temporal alignment step before ICA. Specifically, the EEG signals were shifted to align the peak of the presumed cardiac artifact (defined as the positive EEG peak within 25 ms following the R-peak), identified by visual inspection of the heartbeat-locked averaged EEG signals, with the ECG R-peak. The temporal shift was determined separately for the frontal and parietal EEG channels. ICA was then applied to the aligned, epoched EEG and ECG signals. The cardiac-related independent component was automatically identified as the component showing the strongest Pearson correlation with the ECG signal, calculated using MATLAB’s *corrcoef()* function. This component was set to zero, and the EEG signals were reconstructed from the remaining components. Finally, the EEG signals were shifted back to their original temporal positions to preserve their alignment with the cardiac cycle.

#### 2.6. Baseline correction

Following CFA correction, baseline correction was applied to EEG epochs to minimize amplitude offsets and facilitate comparison across recordings. In human HEP research, reported baseline intervals vary considerably, ranging from −300 to +50 ms relative to the R-peak (Steinfath et al., 2026). Given the substantially shorter cardiac intervals in mice, we selected a baseline window extending from −50 to −20 ms before each R-peak, based on visual inspection of the EEG signals. The mean EEG amplitude within this interval was subtracted from each epoch.

#### 2.7. Control analysis

Surrogate analysis was performed to assess the temporal specificity of the extracted HEP waveforms (Steinfath et al., 2025). Within each vigilance state, R-peak timings were randomly shifted by up to ±200 ms within continuous artifact-free segments, preserving the number of eligible heartbeats. This procedure was repeated 200 times, using the same epoching window (−50 to +100 ms) and baseline interval (−50 to −20 ms) as the original HEP analysis. The resulting surrogate waveforms were averaged and compared with the original HEPs for each EEG channel.

## RESULTS

The proposed HEP analysis pipeline was applied to three continuous EEG and ECG recordings from two freely behaving mice, including two recordings from the same animal.

Following motion artifact rejection, a total of 1,825,915 R-peaks were detected, of which 1,317,761 (72.2%) yielded valid heartbeat-locked EEG epochs for subsequent HEP analysis. Across recordings, 248,291 epochs were retained during wakefulness (46.3% of detected R-peaks), 849,060 during NREM sleep (83.5%), and 220,410 during REM sleep (80.9%).

Figure 1 illustrates the main processing steps, including EEG and ECG filtering (Figure 1A), kurtosis-based motion artifact rejection (Figure 1B), R-peak detection (Figure 1C), heartbeat-locked epoching and baseline correction (Figure 1D), and ECG-informed cardiac field artifact correction (Figure 1E). Surrogate heartbeat analysis yielded nearly flat averaged waveforms across vigilance states, in contrast to the heartbeat-locked responses observed in the original HEPs (Figure 1F), supporting their temporal specificity to cardiac events. Finally, HEP waveforms obtained from three recordings across two mice were superimposed to provide a qualitative assessment of waveform variability across recordings and vigilance states (Figure 1G).

**Figure 1.**
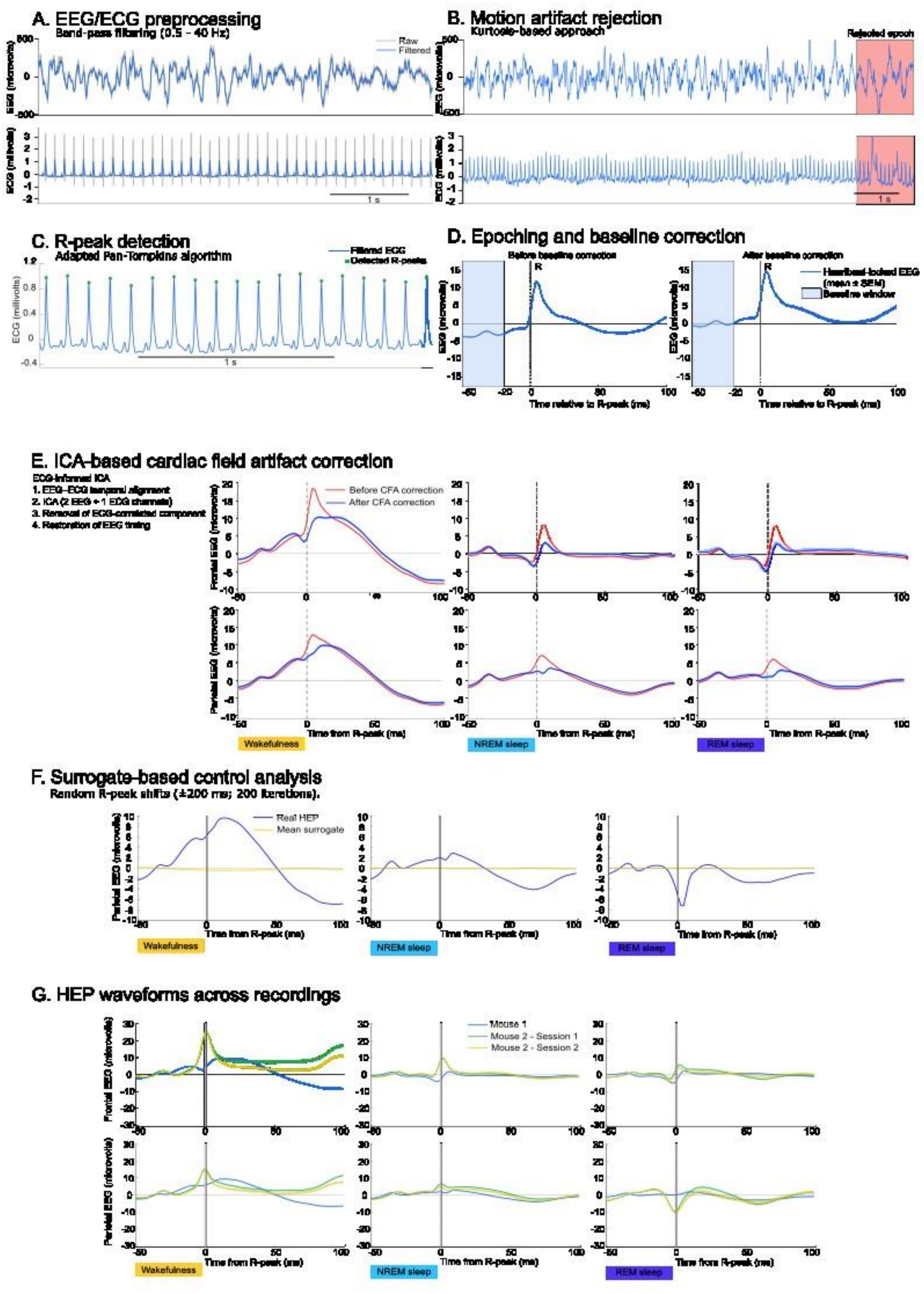
Performance and key parameters of the heartbeat-evoked potential (HEP) analysis pipeline in mice. **(A)** Representative EEG and ECG signals before (gray) and after (blue) band-pass filtering (0.5–40 Hz). **(B)** Illustration of kurtosis-based motion artifact rejection, with a rejected EEG/ECG segment highlighted in red. **(C)** Filtered ECG signal showing automatically detected R-peaks (green markers) using a modified Pan–Tompkins algorithm adapted to murine cardiac rhythms. **(D)** Heartbeat-locked EEG waveforms before and after baseline correction, illustrating the epoching window (−50 to +100 ms relative to the R-peak) and baseline interval (−50 to −20 ms). Baseline correction was performed by subtracting the mean EEG amplitude within this interval from each epoch. **(E)** ECG-informed independent component analysis (ICA) for cardiac field artifact (CFA) correction, incorporating two EEG channels (frontal and parietal) and one ECG channel. Following temporal alignment of the EEG and ECG signals, the independent component most strongly correlated with the ECG signal was identified and removed before EEG reconstruction and restoration of the original temporal alignment. Averaged HEP waveforms before (red) and after (blue) CFA correction are shown for both EEG channels across wakefulness, non-rapid eye movement (NREM) sleep, and rapid eye movement (REM) sleep. **(F)** Surrogate-based control analysis comparing HEP waveforms obtained from actual R-peak timings (blue) with the mean waveforms obtained from surrogate R-peak timings (yellow), generated by randomly shifting R-peaks by up to ±200 ms over 200 iterations. Results are shown for the parietal EEG channel across three vigilance states: wakefulness, NREM sleep, and REM sleep. **(G)** HEP waveforms obtained from three recordings across two mice (one recording from the first mouse and two from the second), superimposed for frontal and parietal EEG channels across the three vigilance states to illustrate variability across recordings. Vertical lines indicate the ECG R-peak (t = 0 ms).

## DISCUSSION

The present work provides, to our knowledge, the first detailed methodological framework for extracting heartbeat-evoked potentials (HEPs) from simultaneous EEG and ECG recordings in freely behaving mice. Building on analytical approaches established in human research, we developed a practical pipeline addressing the physiological and technical constraints of murine electrophysiology. Applied to exploratory recordings across wakefulness, NREM sleep, and REM sleep, the pipeline yielded identifiable heartbeat-locked EEG waveforms following artifact correction. Surrogate heartbeat analyses produced nearly flat averaged waveforms, supporting the temporal specificity of the extracted responses to cardiac events. Moreover, two recordings from the same animal provided an initial qualitative assessment of waveform consistency. Together, these observations support the feasibility of extracting heartbeat-related EEG responses in mice using a structured analytical approach.

Adapting human HEP methodology to murine electrophysiology requires accounting for species-specific physiological characteristics and electrophysiological signal dynamics. First, the substantially higher cardiac and respiratory frequencies in mice influence the selection of EEG and ECG filtering parameters. Although higher high-pass cutoffs may attenuate respiratory-related activity, they may also remove neural signals potentially relevant to cardiac processing. We therefore retained a relatively conservative 0.5–40 Hz band-pass filter, consistent with human HEP methodologies (Steinfath et al., 2026), while acknowledging that the optimal frequency range for murine HEPs remains to be established. Second, the high murine heart rate required modifications to the Pan–Tompkins algorithm (Pan & Tompkins, 1985), particularly its minimum R–R interval, moving-average window, and T-wave discrimination parameters. Third, shorter cardiac cycles motivated the use of a reduced heartbeat-locked epoch (−50 to +100 ms), compared with the longer windows commonly employed in humans (Steinfath et al., 2026). This adaptation reduces, but does not eliminate, the potential influence of adjacent cardiac events. Similarly, the baseline interval (−50 to −20 ms) was selected to accommodate the shorter cardiac cycle, although its suitability should be evaluated across different heart rates and vigilance states. Finally, CFA correction represents a particularly important methodological challenge. Because only two EEG channels were available, we incorporated the ECG signal as an additional input to ICA, together with a temporal alignment procedure designed to account for the delay between the ECG R-peak and the corresponding cardiac artifact in the EEG (Dirlich et al., 1998). This ECG-informed approach offers a practical strategy for recordings with limited electrode coverage, but its ability to distinguish cardiac artifacts from heartbeat-related neural activity requires further investigation.

Toward standardized rodent HEP research, the present framework addresses a methodological gap in a field where electrophysiological investigations of cardiac interoception remain scarce (Li et al., 2015; Shiramatsu et al., 2024). Recent reviews have highlighted substantial heterogeneity in human HEP research, particularly regarding filtering, epoch selection, baseline correction, and cardiac field artifact (CFA) removal (Steinfath et al., 2026; Virjee et al., 2026). Similar variability could impede the development of rodent HEP research if analytical procedures are not clearly documented from the outset. Our approach therefore emphasizes transparent reporting of preprocessing parameters, motion artifact rejection thresholds, epoch boundaries, baseline selection, and CFA correction procedures. Importantly, these parameters should not be regarded as universally optimal settings, but rather as an initial framework that can be systematically evaluated and refined. The inclusion of surrogate heartbeat analysis provides an additional methodological control by examining whether the extracted waveforms depend on the temporal alignment between EEG activity and cardiac events (Steinfath et al., 2025). However, surrogate analyses cannot independently establish the neuronal origin of the extracted responses, since residual cardiac artifacts are also time-locked to heartbeats. Establishing these methodological foundations would facilitate comparisons across laboratories, recording configurations, and experimental conditions, while supporting the interpretation of rodent findings in relation to human HEP research.

Several limitations should be acknowledged. First, this exploratory investigation included only two mice and three recordings, with repeated measurements available from a single animal. Consequently, the findings demonstrate methodological feasibility rather than population-level reproducibility, and the apparent consistency across repeated recordings cannot establish interindividual reliability. Second, the use of only two EEG electrodes limits spatial characterization of heartbeat-related activity and constrains the ability of ICA to separate neural and cardiac sources. Although incorporating the ECG signal facilitated identification of a cardiac-related component, removing this component may also eliminate neural activity correlated with the cardiac cycle. Conversely, residual CFA contamination cannot be excluded. Third, artifact rejection relied exclusively on ECG-derived criteria, potentially leaving EEG-specific artifacts undetected. Moreover, several analytical parameters, including filtering cutoffs, artifact rejection thresholds, epoch duration, and baseline selection, were selected empirically rather than systematically optimized. Their generalizability across animals, vigilance states, and experimental conditions therefore remains uncertain. Finally, the surrogate analysis was descriptive and did not provide a formal statistical assessment of heartbeat-related temporal specificity. Future studies should evaluate the proposed pipeline in larger cohorts, across different strains and sexes, and using recording configurations with greater spatial coverage.

The broader objective of this methodological work is to facilitate the development of rodent models for investigating the neural mechanisms of cardiac interoception. While human HEP studies have established associations with perceptual, cognitive, and affective processes, the underlying cellular and circuit-level mechanisms remain incompletely understood (Park & Blanke, 2019; Verdonk et al., 2025). Animal models provide opportunities to investigate these mechanisms through invasive recordings and targeted interventions that are difficult to implement in humans (Avidan et al., 2026; Verdonk et al., 2025). However, establishing meaningful translational links requires analytical methods adapted to species-specific physiology and a careful evaluation of whether the recorded responses reflect comparable neural processes. The framework presented here represents an initial methodological step toward this goal. By making the processing procedures explicit and identifying the principal challenges associated with murine HEP extraction, this work provides a foundation for future studies aimed at characterizing the neural mechanisms of brain–heart interactions and assessing their functional relevance across species.

## CONCLUSION

Heartbeat-evoked potentials (HEPs) are increasingly used to investigate cardiac interoception in humans, yet methodological guidance for rodent studies remains limited. Here, we present a practical pipeline for extracting HEPs from EEG-ECG recordings in freely behaving mice, adapting established human methodologies to murine physiological and technical constraints. We provide physiologically informed recommendations for EEG filtering, movement artifact rejection, R-peak detection, epoch selection, cardiac field artifact correction, and baseline correction, while emphasizing methodological comparability with human HEP research. Although further validation across larger datasets and recording configurations is needed, this framework represents a step toward standardized and reproducible HEP analysis in rodents, supporting future translational investigations of brain–heart interactions.

## Disclaimer

The opinions and assertions expressed herein are those of the authors and do not necessarily reflect the official policy or position of their affiliated institutions.

## Author Contributions

CV and FC conceived and designed the analysis. FC acquired the data. MD and MC performed the data analysis, under the supervision of CV and FC. MD, CV, and FC drafted the manuscript. All authors critically reviewed the manuscript for important intellectual content and approved the final version for submission.

## Ethics statement

All animal procedures were conducted in accordance with the ARRIVE guidelines and the European Directive 2010/63/EU on the protection of animals used for scientific purposes. The experimental protocol was approved by the appropriate institutional ethics committee (Approval No. AP513000 on 25 October 2021).

## Data availability statement

The data and MATLAB scripts supporting this study will be made publicly available in an open-access repository upon publication of the article. They are not publicly accessible during the peer-review process.

## Disclosure of Generative AI Use

Portions of this manuscript were edited with assistance from OpenAI’s GPT-5.6 Sol Instant model. The tool was used to improve the clarity, language, and organization of the manuscript, and to assist in the design and generation of the graphical abstract, based on concepts, specifications, and iterative guidance provided by the authors. It was not used to generate original scientific ideas, hypotheses, interpretations, or conclusions. All intellectual content was developed, critically evaluated, and verified by the authors, who assume full responsibility for the integrity, accuracy, and originality of the manuscript.

## REFERENCES

Avidan, G., Allen, M. G., Khalsa, S. S., Nord, C. L., Petzschner, F. H., & Rozenkrantz, L. (2026). Six Challenges for a Mechanistic Science of Human Interoception. J Neurosci, 46(45). 10.1523/jneurosci.1178-26.2026

Coll, M. P., Hobson, H., Bird, G., & Murphy, J. (2021). Systematic review and meta-analysis of the relationship between the heartbeat-evoked potential and interoception. Neuroscience & Biobehavioral Reviews. 10.1016/j.neubiorev.2020.12.012

de Cheveigné, A., & Nelken, I. (2019). Filters: when, why, and how (not) to use them. Neuron, 102(2), 280–293. 10.1016/j.neuron.2019.02.039

Delorme, A., & Makeig, S. (2004). EEGLAB: an open source toolbox for analysis of single-trial EEG dynamics including independent component analysis. Journal of neuroscience methods, 134(1), 9–21. 10.1016/j.jneumeth.2003.10.009

Delorme, A., Sejnowski, T., & Makeig, S. (2007). Enhanced detection of artifacts in EEG data using higher-order statistics and independent component analysis. NeuroImage, 34(4), 1443–1449. 10.1016/j.neuroimage.2006.11.004

Dirlich, G., Dietl, T., Vogl, L., & Strian, F. (1998). Topography and morphology of heart action-related EEG potentials. Electroencephalography and Clinical Neurophysiology, 108(3), 299–305. 10.1016/s0168-5597(98)00003-3

Dirlich, G., Vogl, L., Plaschke, M., & Strian, F. (1997). Cardiac field effects on the EEG. Electroencephalography and Clinical Neurophysiology, 102(4), 307–315. 10.1016/s0013-4694(96)96506-2

Fittipaldi, S., Abrevaya, S., Fuente, A., Pascariello, G. O., Hesse, E., Birba, A., Salamone, P., Hildebrandt, M., Martí, S. A., Pautassi, R. M., Huepe, D., Martorell, M. M., Yoris, A., Roca, M., García, A. M., Sedeño, L., & Ibáñez, A. (2020). A multidimensional and multi-feature framework for cardiac interoception. NeuroImage, 212, 116677. 10.1016/j.neuroimage.2020.116677

Lardant, E., Kelemen, O., Pialoux, L., Gervy, C., Rea, B., Poly, B., Claverie, D., & Chauveau, F. (2026). Behavioral phenotype analysis highlights sleep heterogeneity and brain cellular activations in a mouse model of PTSD. Neurobiol Stress, 41, 100787. 10.1016/j.ynstr.2026.100787

Li, D., Mabrouk, O. S., Liu, T., Tian, F., Xu, G., Rengifo, S., Choi, S. J., Mathur, A., Crooks, C. P., & Kennedy, R. T. (2015). Asphyxia-activated corticocardiac signaling accelerates onset of cardiac arrest. Proceedings of the National Academy of Sciences, 112(16), E2073–E2082. 10.1073/pnas.1423936112

Pan, J., & Tompkins, W. (1985). A real-time QRS detection algorithm. IEEE Transactions on Biomedical Engineering(3), 230–236. 10.1109/IEMBS.1996.647473

Park, H. D., & Blanke, O. (2019). Heartbeat-evoked cortical responses: Underlying mechanisms, functional roles, and methodological considerations. NeuroImage, 197, 502–511. 10.1016/j.neuroimage.2019.04.081

Shiramatsu, T. I., Kumagai, S., Oshima, K., & Takahashi, H. (2024). Putative heartbeat-evoked potentials in rats and its spatial distribution in the temporal cortex. Annu Int Conf IEEE Eng Med Biol Soc, 2024, 1–4. 10.1109/embc53108.2024.10782837

Steinfath, P., Azanova, M., Kapralov, N., Loesche, T., Enk, L., Nikulin, V., & Villringer, A. (2026). Heartbeat-Evoked Responses in M/EEG: A Systematic Review of Methods With Suggestions for Analysis and Reporting. Psychophysiology, 63(4), e70297. 10.1111/psyp.70297

Steinfath, P., Herzog, N., Fourcade, A., Sander, C., Nikulin, V., & Villringer, A. (2025). Validating genuine changes in heartbeat-evoked potentials using pseudotrials and surrogate procedures. Imaging Neuroscience, 3, IMAG–a. 10.1162/IMAG.a.30

Verdonk, C., Ajijola, O. A., & Khalsa, S. S. (2025). Toward a multidisciplinary neurobiology of interoception and mental health. Current opinion in neurobiology, 94, 103084. 10.1016/j.conb.2025.103084

Virjee, R.-I., Kandasamy, R., Garfinkel, S. N., Carmichael, D. W., & Yogarajah, M. (2026). Review of methods to derive the heartbeat-evoked potential: past practices and future directions. Social cognitive and affective neuroscience, 21(1), nsag057. 10.1093/scan/nsag057

Wang, J., Li, E., An, X., & Ming, D. (2026). Heartbeat-evoked potentials reveal interoceptive dysfunction in clinical disorders: Experimental frameworks and promising applications. Psychological medicine, 56, e216, Article e216. 10.1017/S003329172610453X

